# Spatially resolved SIP syncytium fibroblasts undergo divergent remodeling in modeled inflammatory and fibrotic ileitis

**DOI:** 10.64898/2026.12.29.777279

**Authors:** Erifili Lianopoulou, Konstantinos Apostolou-Karampelis, Aikaterini Nanou, Lida Iliopoulou, Konstantinos Ntatsoulis, George Kollias

## Abstract

Understanding the transition from chronic intestinal inflammation to fibrostenosis in Crohn’s disease (CD) remains challenging, partly due to the limited cellular and spatial characterization of experimental models recapitulating human fibrotic pathology. Here, we leverage two murine models of CD-like ileitis with divergent fibrotic outcomes, the inflammation-dominant *Tnf* ^ΔARE^ and the fibrosis-prone SAMP/YitFc (SAMP), to investigate the anatomical and cellular determinants of intestinal wall remodeling. Combining whole transcriptome and high-resolution spatial profiling, we uncover context-dependent and compartment-specific alterations across disease progression. Notably, we resolve a fibroblast population restricted to the muscularis propria, spatially associated with smooth muscle cells (SMCs) and interstitial cells of Cajal (ICC), together reminiscent of the SIP syncytium functional unit. Comparative analysis of multicellular niches reveals divergent remodeling of this micro-anatomical tissue environment, with progressive SIP fibroblast accumulation and acquisition of an extracellular matrix (ECM)-associated program in SAMP pathology, contrasting with a predominantly inflammatory signature in *Tnf* ^ΔARE^ ileitis. These changes are accompanied by distinct spatial relationships with the enteric nervous system (ENS) and immune compartment. Cross-species comparison further reveals transcriptional correspondence with human SIP and inflammatory fibroblast states, while SAMP fibroblasts additionally align with collagen-high fibroblasts in human strictures. Collectively, our findings highlight the muscle layer as an important site of intestinal inflammatory and fibrotic remodeling and provide a spatially informed translational framework for future mechanistic work on fibrostenotic CD.

## Introduction

Inflammatory bowel disease (IBD) is a chronic inflammatory disorder of the gastrointestinal tract with intermittent course and increasing prevalence worldwide. Although incompletely defined, IBD etiopathogenesis lies in the complex interplay between genetic susceptibility, environmental factors and altered microbiota that ultimately leads to profound immune system deregulation ^1^. IBD encompasses two distinct clinical conditions, namely Crohn’s disease (CD) and ulcerative colitis (UC), with distinguishing pathophysiological patterns, sites of manifestation and microscopic features. Unlike UC, where inflammation is mainly colonic and continuous, CD lesions most often involve the terminal ileum following a patchy and penetrating pattern ^1–3^. Upon chronicity, the transmural nature of CD pathology predisposes patients to fibrostenotic disease, with at least 4 times higher incidence compared to UC. This severe IBD complication is a maladaptive wound healing response characterized by excessive ECM deposition, progressively leading to luminal narrowing, bowel obstruction and severe functional impairment ^4^.

Immune-targeting small molecules and biologics have significantly advanced the management of CD. Nevertheless, response to treatment is confined to a subset of patients, while therapy-induced regression of inflammation fails to resolve fibrotic manifestations, leaving surgical intervention rates relatively unchanged ^4^. The refractoriness of CD to immunosuppressants highlights the critical contribution of cell types beyond the immune compartment in disease progression. Among them, fibroblasts are well-appreciated as instrumental regulators of the intestinal milieu, implicated in epithelial barrier integrity, microbial sensing, ECM remodeling and immunity ^5,6,8^. In IBD, a great body of high-resolution transcriptomic studies witness that fibroblasts engage in intimate crosstalk with almost every immune cell type, both as responders to the cytokine-rich microenvironment (TNF, IL-1, IL-6) and as amplifiers of the inflammatory pathology (CXCL5, CXCL6, CCL2, IL-11) ^7,9–13^. This vicious cycle progressively stimulates pro-fibrotic programs in fibroblasts implicating an array of context-dependent cell states (MMP^+^WNT5A^+^CDH11^+^, IL-11^+^, CTHRC1^+^ and FAP^+^TWIST1^+^) ^14–17^. Of note, these inflammatory and fibrotic fibroblast identities are dictated by unique open chromatin configurations, and map on discrete anatomical niches within the bowel wall and adjacent mesenteric tissue ^18^. Additionally, their presence in human tissues is increasingly being associated with anti-TNF resistance rendering fibroblast states as potent determinants of tissue response to therapy ^9,12,16,20^.

Clinically relevant evidence for a critical role of fibroblasts in CD and CD-related fibrosis emerges from human spatial and single cell transcriptomic atlases of endoscopic biopsies and full-thickness surgical specimens ^15,19^. However, mechanistic insights into fibroblast pathogenic activation, especially in the fibrotic context, remain limited, deriving primarily from murine colonic tissue of chemically induced disease models that poorly recapitulate human stricturing CD ^21^. Such paucity of data from relevant murine models impedes experimental validation of hypotheses generated from human studies, thus hindering the identification of conserved disease mechanisms across species and limiting the translational relevance of the patient-derived -omic resources.

To address this gap, in this work we spatially interrogate two well-established murine models of CD-like ileitis with divergent fibrotic outcomes; the inflammation-dominant *Tnf* ^ΔARE^ ^22^ and the fibrosis-prone SAMP/YitFc (SAMP) ^23^. By integrating high throughput with single-cell spatial transcriptomics (ST), we characterize compartment-specific alterations in epithelial, immune and stromal populations, and delineate their reorganization in multicellular niches during disease progression. Also, we bring the muscularis propria into the spotlight, an anatomically relevant yet comparatively understudied compartment in intestinal fibrosis, to identify a muscle layer-restricted fibroblast population displaying strong molecular correspondence to pathogenic fibroblasts associated with human stricturing disease. We additionally resolve the cellular microenvironment of this fibroblast subset revealing its organization into the SIP syncytium functional unit, as well as tracking its cellular remodeling under inflammatory and fibrotic conditions. Collectively, this work establishes the first, to our knowledge, spatial framework of modeled ileitis encompassing divergent inflammatory and fibrotic disease trajectories. By bridging observations in human disease with insights from experimental models, our findings provide a comprehensive resource for investigating stromal heterogeneity and tissue remodeling in fibrostenotic CD.

## Results

### Differential contribution of anatomical layers underlies bowel wall thickening in CD-like ileitis and fibrosis

To investigate the pathophysiology underlying CD-like ileitis that progresses toward fibrosis, we employed the congenic SAMP/YitFc (SAMP) model, which recapitulates key aspects of human intestinal disease, including fibrostenotic features. Tissues from animals aged over 40 weeks were collected and histologically juxtaposed with terminal ilea from 6-month-old *Tnf* ^ΔARE^ mice, that develop TNF-driven penetrating disease in the absence of fibrotic manifestations.

H&E staining of ileal tissues showed increased bowel wall thickness in both models relative to their respective control strains (SAMP vs. AKR and *Tnf* ^ΔARE^ vs. WT), reflecting perturbed mucosal architecture and transmural immune cell infiltration. However, the underlying histopathological features differed substantially. In *Tnf* ^ΔARE^ mice, bowel wall expansion was primarily associated with villous blunting, extensive submucosal immune cell influx and disruption of the muscle layer secondary to transmural inflammation. In contrast, SAMP mice exhibited comparatively milder inflammatory infiltrates and limited submucosal expansion, but pronounced crypt elongation and muscular hypertrophy, accompanied by accumulation of collagen deposits, as assessed with Sirius red staining (Fig. 1A). These divergent histopathological features suggest that, although both models are equally relevant to the human disease, they might engage distinct molecular programs across the anatomical compartments of the intestinal wall.

**Figure 1:**
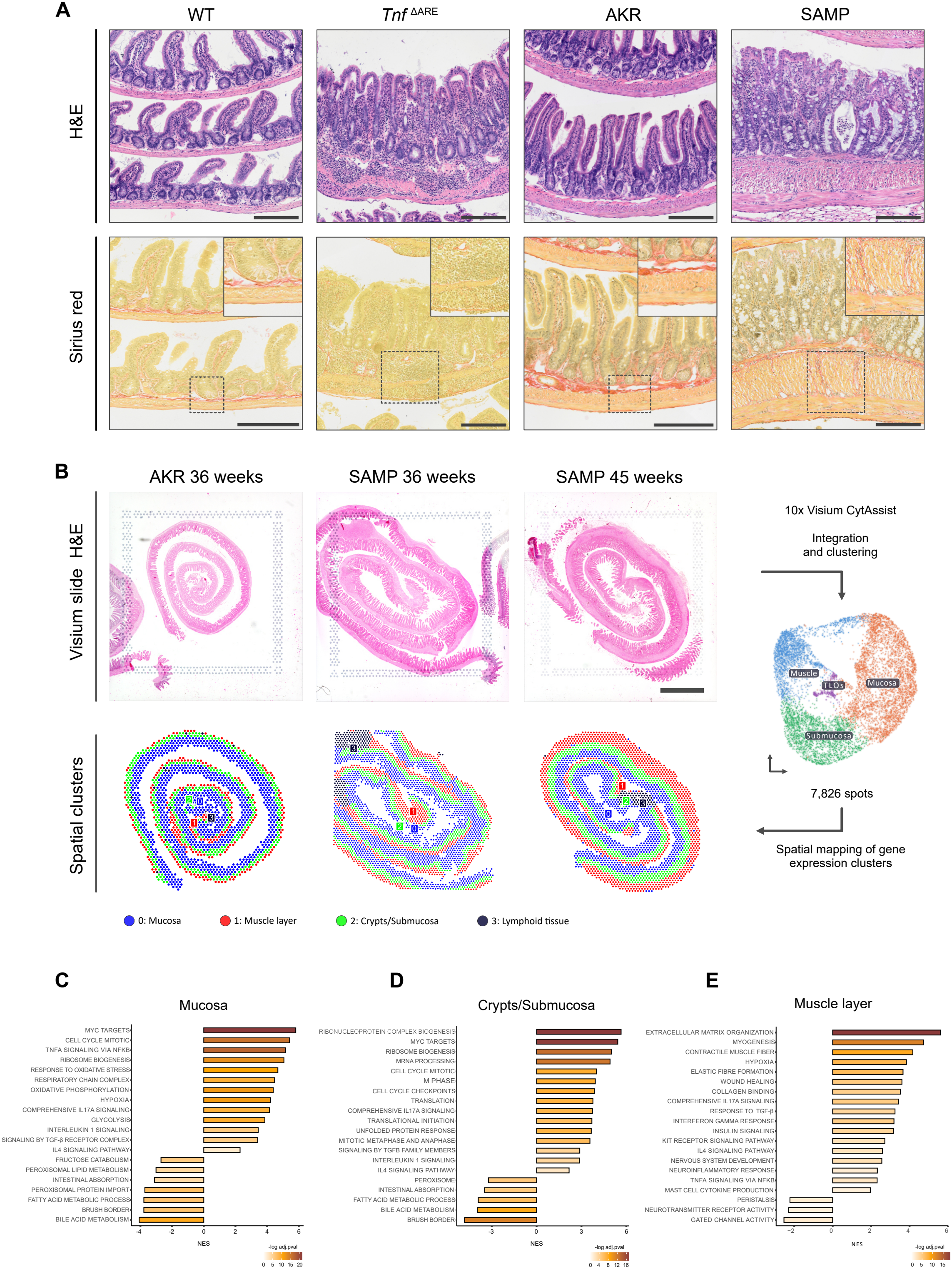
Distinct histologic and transcriptomic hallmarks underlie intestinal disease in murine ileitis and fibrosis. (A) Ileal histology sections from *Tnf* ^ΔARE^ (6 months old) and SAMP (>40 weeks old) mice along with age-matched controls (WT and AKR). Sections were stained with H&E and Sirius Red to assess inflammation and fibrosis, respectively (scale bar, 200 μm). Insets of dashed areas are shown at the top right corner of each image. (B) H&E-stained AKR and SAMP ileal samples profiled via Visium spatial transcriptomics; UMAP representation of integrated Visium spots forming 4 spatial clusters depicted in distinct colors. (C) Barplots illustrating significantly deregulated pathways (adjusted p-value < 0.05) per intestinal layer across AKR and SAMP ileal samples, as assessed with GSEA; the x-axis and the color scale represent the normalized enrichment score (NES) and the -log_10_ (adjusted p-value), respectively.

To elucidate the molecular contributions of individual intestinal layers to fibrosis, we applied Visium ST on ileal tissues harvested from 36-week-old AKR along 36- and 45-week-old SAMP mice, representing established and advanced disease stages, respectively. Following quality control, sample integration and unsupervised clustering of Visium spots, we identified four spatially distinct clusters that recapitulate the major anatomical compartments of the intestine: (0) mucosa - MU, (1) muscle layer – ML, (2) crypts/submucosa – SM, (3) lymphoid tissue (Fig. 1B). Layer-wise functional characterization of the Visium spatial clusters revealed a compartment-specific but interconnected response to chronic ileitis, encompassing epithelial dysfunction, inflammatory activation, regenerative processes and tissue remodeling (Fig. 1C-E). In the mucosa, enrichment of IL-1, IL-17A, TNF/NF-κΒ and IL-4 signaling, together with hypoxia and oxidative stress signatures, reflected an inflammatory and metabolically stressed environment dominated by the synergy of Th1/Th2 immune responses, as previously reported ^24^. In parallel, the concomitant downregulation of pathways related to intestinal absorption and fatty acid metabolism indicated loss of differentiated absorptive epithelial functions (Fig. 1C). This observation aligns with previous studies demonstrating reduced absorptive enterocytes and decreased expression of bile acid transporters in the epithelium of SAMP mice compared to AKR controls ^25,26^. In the crypts/submucosa, pronounced enrichment of biological processes related to mitotic activity, ribosome biogenesis and protein synthesis, alongside inflammatory signaling, suggested increased cellular turnover and regenerative demands. These changes may be related to the altered crypt stem-cell populations previously described in this model reflecting epithelial renewal and regenerative processes to maintain mucosal integrity in response to inflammatory injury (Fig. 1D). Interestingly, the muscle layer exhibited a distinct transcriptional response characterized by inflammatory activation and extensive structural and metabolic remodeling. The enrichment of IL-4, TNF, IFNγ and IL-17 signaling, together with mast cell cytokine production, further corroborates a synergistic Th1/Th2 inflammatory environment in SAMP ileitis. Notably, these inflammatory signatures coincided with TGF-β response, collagen binding, wound healing and elastic fiber formation, indicating activation of ECM remodeling and fibrotic programs. Moreover, enrichment of myogenesis, contractile muscle fiber and insulin signaling pathways support alterations in muscle-associated structural and metabolic processes, potentially reflecting adaptation of the muscular compartment to chronic inflammatory injury. Finally, enrichment of KIT receptor and neuroinflammatory signaling, coupled with reduced neurotransmitter receptor activity, gated channel activity and peristalsis-associated pathway, raises the possibility of a perturbed neuromuscular regulation (Fig. 1E). Collectively, these findings extend previous characterization of SAMP pathology by providing a spatially resolved molecular perspective of intestinal disease, linking complex inflammatory responses and impaired epithelial differentiation to compensatory regeneration and fibrotic remodeling of the deeper intestinal wall.

### Spatially resolved single-cell profiling uncovers compartment-specific cellular remodeling in murine intestinal fibrosis

To chart the cellular and spatial dynamics of the SAMP inflammatory and fibrotic phenotype at the single cell level, we performed Xenium ST on ileal tissues collected at established (36 weeks of age) and advanced (45 weeks of age) disease stages. Using a 5,000 (5K) gene panel with multimodal cell segmentation, we profiled 527,581 informative cells, spanning the major intestinal compartments (epithelium, stroma and immune cells) and clustering into 25 cell populations (Fig. 2A). Leveraging this atlas, we explored the cellular landscape across ileitis progression.

**Figure 2:**
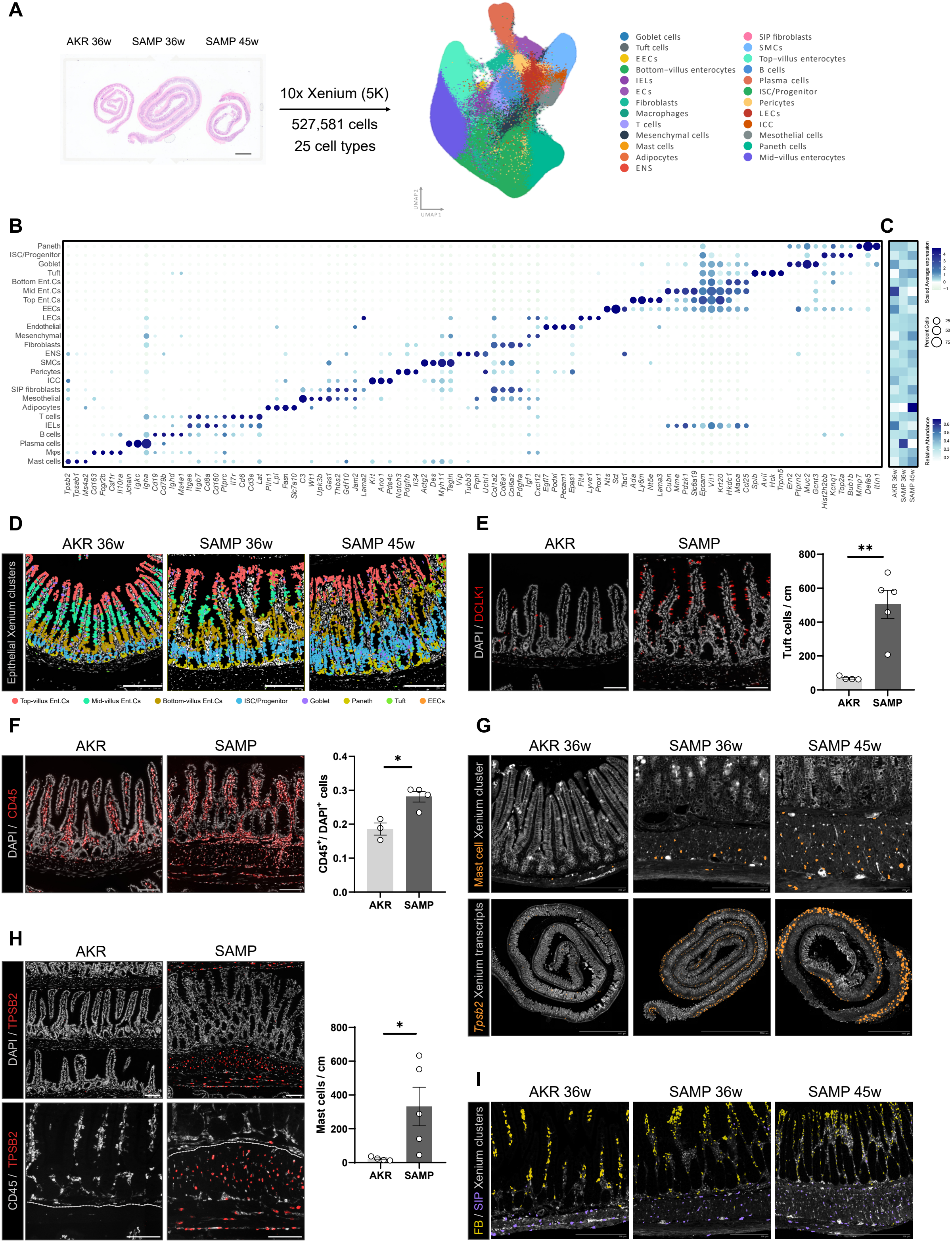
Xenium reveals spatially restricted features of SAMP pathology. (A) Schematic workflow of spatial transcriptomic profiling of AKR and SAMP ilea at designated timepoints using the 10x Xenium Prime 5K Mouse Pan-Tissue and Pathways Panel combined with multimodal cell segmentation; UMAP representation of single cells across integrated samples, as identified with Xenium. (B) Marker gene expression across Xenium clusters. Scaled average expression and percentage of expressing cells are indicated by dot color and size, respectively. (C) Relative abundance of individual cell types within each tissue, normalized across samples. (D) Spatial distribution of Xenium epithelial clusters across samples using the Xenium Explorer visualization tool (scale bar, 200 μm). (E) Ileal sections from AKR and SAMP mice (>40 weeks of age) stained against DCLK1 and DAPI (scale bar, 100 μm). Quantification of DAPI^+^ DCLK1^+^ cells was performed with QuPath software (n = 4-5 mice, unpaired two-tailed Student’s t-test, ± SEM). (F) Ileal sections from AKR and SAMP mice stained against CD45 (scale bar, 100 μm). Quantification of DAPI^+^ CD45^+^ cells was performed with QuPath software (n = 4-5 mice, unpaired two-tailed Student’s t-test, ±SEM). (G) Spatial distribution of mast cell Xenium cluster (scale bar, 200 μm) and spatial expression of the *Tpsb2* gene across samples using the Xenium Explorer visualization tool (transcript point size, 15; scale bar, 2 mm for AKR 36w and SAMP 45w, 5 mm for SAMP 36w). (H) Ileal sections from AKR and SAMP mice (>40 weeks) of age stained against CD45, TPSB2 and DAPI (scale bar, 100 μm). Quantification of DAPI^+^ CD45^+^ TPSB2^+^ cells was performed with QuPath software (n = 4-5 mice, unpaired two-tailed Student’s t-test, ± SEM). In higher magnification images the dashed line demarcates the muscle layer from the mucosa/submucosa. (I) Spatial distribution of fibroblast (FB) and SIP fibroblast (SIP) Xenium clusters across samples using the Xenium Explorer visualization tool (scale bar, 200 μm for AKR and SAMP 36w, 500 μm for SAMP 45w).

Within the epithelium, Xenium captured stem cells, cells of the secretory lineage (Paneth, tuft, goblet and enteroendocrine cells) and 3 populations of enterocytes (EntCs), shaping distinct zonation patterns across the crypt-villus axis (Fig. 2B, D). Spatial analysis revealed substantial epithelial remodeling in disease. Progenitor cells progressively expanded beyond the crypt niche, contrasting a significant reduction of mid-villus absorptive enterocytes (*Cubn*, *Mme*, *Pdzk1*, *Slc6a19*) (Fig. 2C, D), overall depicting that the mucosal abnormalities identified with Visium correspond to specific cellular changes delineated with Xenium. These findings align with previous reports of crypt elongation and expansion of the proliferative zone, as well as impairment of intestinal absorptive function in SAMP mice, overall reflecting a disequilibrium of epithelial differentiation in response to chronic inflammation. Concurrently, tuft cells were found to be significantly enriched in diseased tissues irrespective of disease stage, a finding independently validated by DCLK1 immunostaining (Fig. 2C, E). Their expansion, previously reported in earlier stages of SAMP pathology ^27^, appears to persist and intensify throughout the disease, corroborating a persistent Th2-skewed immune landscape in this model.

The immune compartment, which significantly expanded in SAMP ilea compared to AKR control (Fig. 2F), was resolved into macrophages, B cells, T cells, plasma cells, mast cells and intraepithelial lymphocytes (IELs) (Fig. 2B). Disease progression was associated with a relatively increased abundance of macrophages, B cells and mast cells, accompanied by a progressive reduction in IELs (Fig. 2C). Plasma cells, although abundant in 36-week-old SAMP tissue, they were markedly reduced in late disease. Macrophages, B and T cells transmurally infiltrated the bowel of SAMP mice, while plasma cells predominantly occupied the lamina propria and submucosa. Interestingly, mast cell accumulation exhibited spatial specificity to the muscularis propria, where elevated expression of *Tpsb2* gene transcripts (encoding for tryptase beta 2, a trypsin-like serine protease) was restricted to the SAMP muscle layer (Fig. 2G). Immunofluorescence co-staining against TPSB2 and CD45 confirmed the selective accumulation of mast cells within the intestinal muscle layer (Fig. 2H). This observation reveals a previously underappreciated spatial feature of immune remodeling in SAMP fibrosis mirroring reports of mast cell accumulation in the hypertrophic and fibrotic muscle layer of human CD strictures ^28,29^.

Xenium further dissected a diverse stromal landscape comprising cells of the enteric nervous system (ENS), along multiple mesenchymal populations, including smooth muscle cells (SMCs), endothelial (ECs) and lymphatic endothelial cells (LECs), adipocytes, fibroblasts, pericytes, mesothelial cells, interstitial cells of Cajal (ICC) and a broader stromal population with relatively low expression of mesenchymal markers (Fig. 2B). The latter, predominantly occupying the mucosal and submucosal intestinal layers, expanded significantly across disease progression, whereas the rest stromal clusters exhibited less pronounced alterations (Fig. 2C). Notably, the SMC hyperplasia observed histologically was modestly recapitulated by Xenium profiling, likely reflecting reported technical challenges associated with the segmentation of elongated cells. Within fibroblasts, two transcriptionally and spatially distinct subsets were identified; conventional fibroblasts and muscle fibroblasts. The former population exhibited a canonical cell type signature marked by *Col1a2*, *Col6a2* and *Pdgfrα*, and was localized to the mucosal and submucosal layers. In contrast, the second cluster displayed a more specialized molecular profile characterized by additional expression of *Jam2*, *Gdf10* and *Thbs2* and was restricted to the muscularis propria, while increasing in abundance over time (Fig. 2B, C, I). This population resembles a recently described ENS-associated non-mucosal fibroblast subset identified in DSS-induced colitis ^30^, reminiscent of the PDGFRα^+^ cellular component of the SIP (Smooth muscle - Interstitial cell of Cajal - PDGFRα⁺ cell) syncytium functional unit, which coordinates intestinal motility and smooth muscle contractility ^31,32^. Given the unexplored role of SIP-associated fibroblasts in intestinal inflammation and fibrosis, their identification emerges as particularly relevant to SAMP pathology, where fibrosis predominantly affects the muscularis propria. Further investigation of this spatially restricted SIP fibroblast population is therefore warranted to appreciate its contribution in muscle-associated fibrotic remodeling.

In sum, our analysis sets a comprehensive spatial framework of murine CD-related fibrosis that unveils extensive epithelial remodeling and compartment-specific alterations in SAMP immune and stromal populations. These findings, which would be obscured by dissociated tissue analyses that lack tissue context, represent spatially restricted features of SAMP pathology highlighting the concept that fibrosis arises from coordinated, context-dependent alterations rather than persistent inflammation alone.

### A single-cell spatiotemporal atlas of TNF-driven ileitis

Given that single-cell spatial analysis of the fibrotic ileitis model revealed distinct, compartment-specific remodeling associated with fibrosis, we sought to investigate how these patterns might differ in the inflammatory ileitis model, where distinct remodeling processes would be expected. Thus, to extend our spatial characterization of chronic ileitis and investigate cellular features associated with divergent disease outcomes, we performed Xenium spatial transcriptomics (ST) on ileal tissues from *Tnf* ^ΔARE^ mice at two disease stages: 12 weeks of age, corresponding to established ileitis, and 6 months of age, representing advanced disease in the absence of fibrosis. Samples were processed using the same 5,000 (5K) gene panel with multimodal cell segmentation, Xenium run and downstream analytical pipeline as in the AKR-SAMP group, providing a standardized framework for comparative analysis of the two models (Fig. 3A).

**Figure 3:**
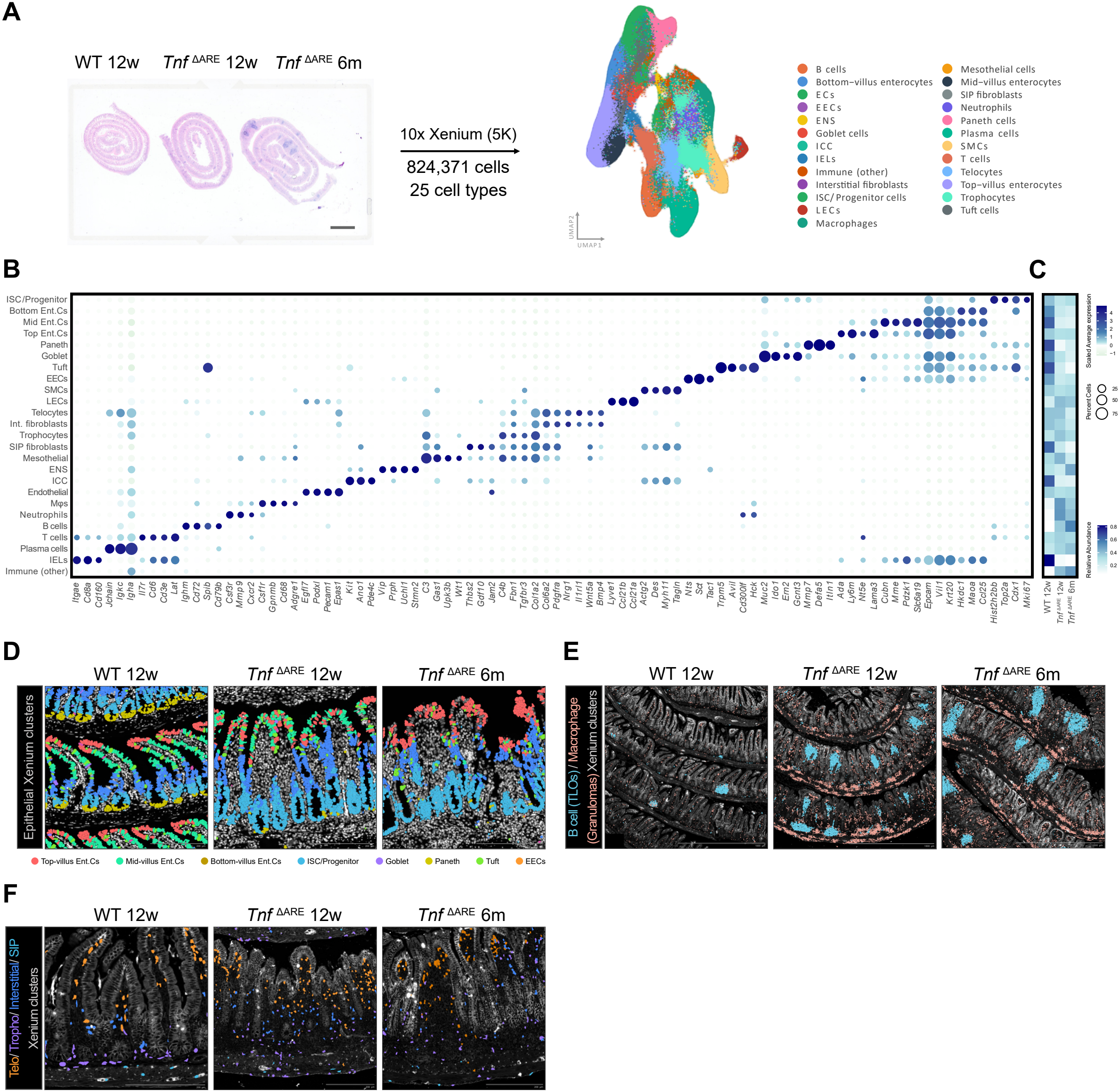
Single-cell spatiotemporal atlas of TNF-driven ileitis. (A) Schematic workflow of spatial transcriptomic profiling of WT and *Tnf* ^ΔARE^ ilea at designated timepoints using the 10x Xenium Prime 5K Mouse Pan-Tissue and Pathways Panel combined with multimodal cell segmentation; UMAP representation of single cells across integrated samples, as identified with Xenium. (B) Marker gene expression across Xenium clusters. Scaled average expression and percentage of expressing cells are indicated by dot color and size, respectively. (C) Relative abundance of individual cell types within each tissue, normalized across samples. (D-F) Spatial distribution of epithelial (D), B cell and macrophage (E), or fibroblast Xenium clusters (F) across samples, using the Xenium Explorer visualization tool. The scale bar for the epithelial and fibroblast clusters is 200 μm, whereas for B cell and macrophage clusters 1 mm. In (E), B cell and macrophage aggregates form spatial clusters corresponding to tertiary lymphoid organs (TLOs) and granulomas, respectively. In (F), annotations are defined as follows: Telo for telocytes, Tropho for trophocytes, Interstitial for interstitial fibroblasts, SIP for SIP fibroblasts.

Across the three ileal samples, we profiled 824,371 informative cells and identified 25 transcriptionally distinct clusters encompassing the major epithelial, immune and stromal compartments (Fig. 3A). Within the epithelium, all the populations identified corresponded to those previously resolved in the AKR-SAMP group, although their relative abundance followed distinct trajectories throughout disease progression (Fig. 3B). In particular, whereas SAMP ileitis was associated with epithelial expansion of the secretory lineage, *Tnf* ^ΔARE^ tissues exhibited its progressive depletion, including Paneth cells and other secretory populations. This observation is consistent with previous reports describing reduced numbers of LYZ1^+^ Paneth cells in this model ^33^. Enterocyte composition was also altered, with progressive depletion of bottom- and mid-villus populations, the latter displaying the most pronounced reduction (Fig. 3C, D). Thus, despite the overall epithelial disorganization, the two models exhibit distinct patterns of epithelial rewiring suggesting that the mechanisms driving epithelial dysfunction are not uniform across the models. Rather, they may reflect distinct adaptations to an inflammatory or fibrotic environment, potentially contributing to the divergent tissue remodeling and disease phenotypes observed in each model.

The immune landscape of *Tnf* ^ΔARE^ ileitis comprised neutrophils, macrophages, B cells, T cells, plasma cells and intraepithelial lymphocytes (IELs), together with a broader population exhibiting relatively low expression of canonical immune markers (Immune other). In agreement with previous findings, most immune populations progressively expanded with disease progression ^7^, whereas IELs declined in relative abundance. Spatial mapping resolved the organization of macrophages into granulomatous structures within the deeper intestinal layers, while B cell localization delineated tertiary lymphoid organs (TLOs), both of which expanded substantially in advanced disease (Fig. 3E). These findings provide a spatial framework for the *in situ* investigation of granulomas and TLOs, enabling the characterization of their cellular composition, tissue architecture and interactions with surrounding intestinal compartments upon inflammatory conditions.

Xenium further resolved a diverse stromal landscape comprising smooth muscle cells (SMCs), interstitial cells of Cajal (ICCs), enteric nervous system (ENS) cells, mesothelial cells, endothelial (ECs) and lymphatic endothelial cells (LECs), alongside four spatially distinct fibroblast populations (Fig. 3B). LECs relatively expanded in diseased tissues, consistent with previous single-cell RNA sequencing findings, whereas SMCs and ICC declined (Fig. 3C). Within the fibroblast compartment, telocytes and interstitial fibroblasts were found to be progressively decreased, with the former localized to the upper villus, whereas the latter corresponded to the PDGFRα ^low^ population localized at the lower villus core and submucosa. In contrast, trophocytes, normally occupying the pericryptal niche, exhibited a modest increase in abundance. SIP fibroblasts, previously identified in the muscularis propria of SAMP mice, were also detected in *Tnf* ^ΔARE^ ilea, but exhibited a marked decline throughout disease progression, contrasting with their progressive accumulation in the fibrotic SAMP model Fig. 3C). Notably, in the *Tnf* ^ΔARE^ muscle layer trophocyte-like cells were also detected. Whether this reflects redistribution of trophocytes towards the muscle layer or, alternatively, a transcriptional shift of resident SIP fibroblasts towards a trophocyte-like state needs to be studied and represents an interesting avenue for investigating the possibility of inflammation-associated stromal plasticity (Fig. 3F).

### Multicellular niches capture inflammation- and fibrosis-induced spatial remodeling

Having identified alterations in cellular population abundances and remodeling across the different cellular compartments, we next sought to investigate how these changes translate into the reorganization of cellular relationships depending on the local microenvironment. Thus, to map higher order structural domains and decode the organization networks of the intestine upon inflammatory and fibrotic conditions, we performed spatial niche analysis in our Xenium SAMP and *Tnf* ^ΔARE^ datasets using the CellCharter algorithm. We recovered 13 and 12 niches, respectively, which we characterized based on their cellular composition, spatial localization and functional properties.

In the AKR-SAMP group, we identified eight mucosal niches, two immune- and two muscle-associated niches, as well as one niche with broad cellular composition and spatial distribution (Fig. 4A). The eight mucosal niches, predominantly comprising epithelial and stromal populations, recapitulated the spatial zonation of the intestinal mucosa along the crypt-villus axis. This organization was reflected in their functional enrichment profiles, with crypt-associated niches displaying predominantly cell cycle-related pathways, whereas more apically localized niches were progressively associated with metabolic activity, epithelial differentiation and structural organization of the villus core (Fig. 4C). Niche abundance analysis further revealed expansion of the stem cell-associated compartment, accompanied by a reduction of the absorptive enterocyte-associated niche. Although an expansion of the secretory epithelial compartment was not detected, this may be readily explained by technical limitations inherent to Xenium-based cell segmentation, as the mucin-rich cytoplasm and distinctive morphology of goblet cells can compromise accurate cell boundary detection and segmentation (Fig. 4B). In parallel, the two immune-related niches, functionally enriched in pathways related to phagocytic activity and adaptive immune responses, increased in abundance in diseased tissues when compared to healthy controls, consistent with the expected accumulation of inflammatory infiltrates (Fig 4B-C). The two muscle-associated niches, both containing SIP fibroblasts, were predominantly linked to ECM organization, neuronal processes and muscle contraction (Fig 4C). Notably, the niche mapping strictly to the muscle layer exhibited a marked proportional expansion in SAMP tissues, which increased with disease severity, suggestive of progressive remodeling of the intestinal muscle compartment (Fig. 4B).

**Figure 4:**
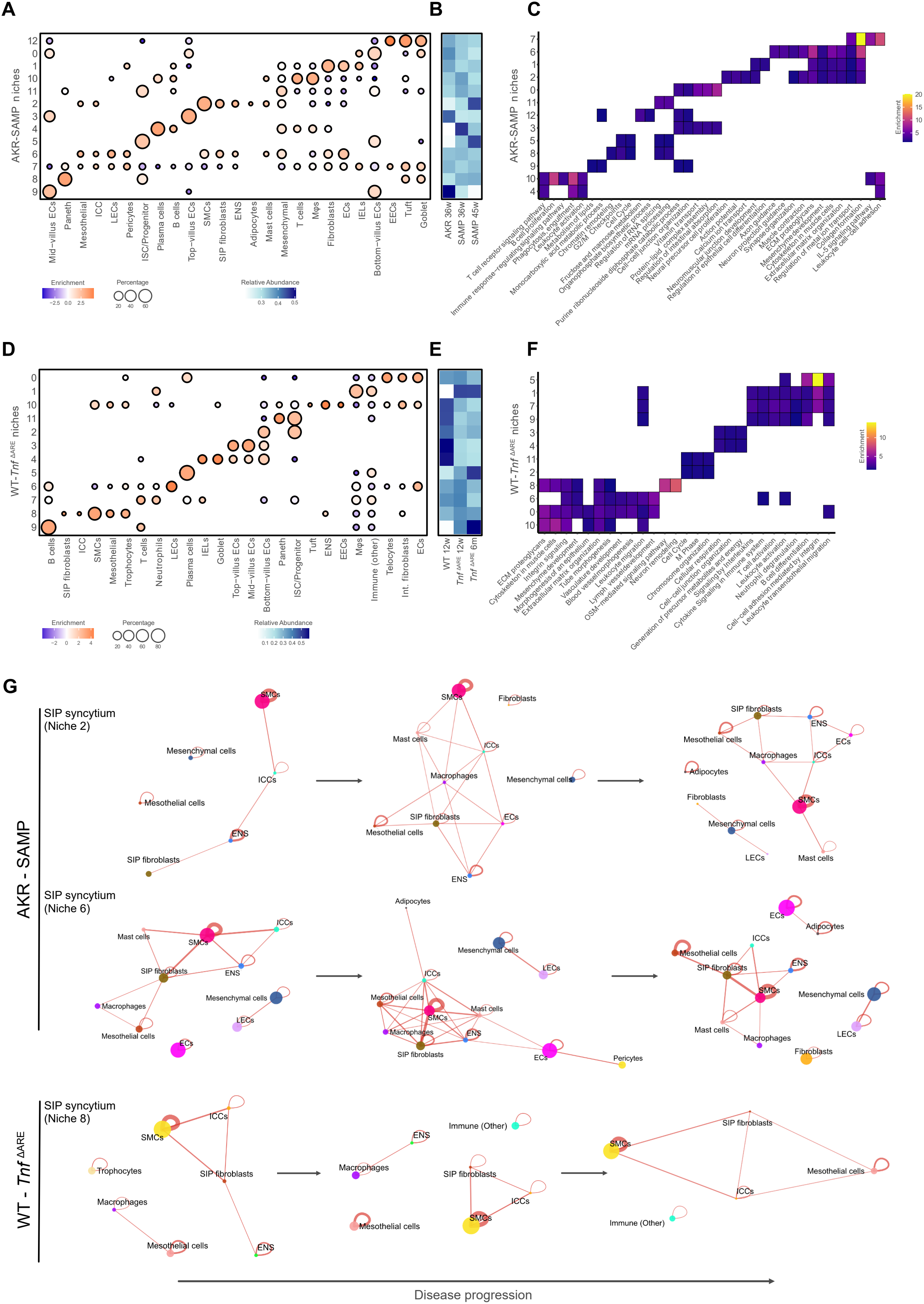
Multicellular niches capture inflammation- and fibrosis-associated spatial remodeling. (A, D) Cell type composition of spatial niches in AKR-SAMP (A) and WT-*Tnf* ^ΔARE^ (D) Xenium datasets; the color scale represents the enrichment score, and the dot size the percentage of each cell type within a niche. (see Methods; *Spatial cell niches*). (B, E) Relative abundance of individual niches within each tissue, normalized across AKR-SAMP (B) and WT-*Tnf* ^ΔARE^ (E) samples. (C, F) Functional characterization of AKR-SAMP (C) and WT-*Tnf* ^ΔARE^ (F) cellular niches, based on statistically significant pathways (adjusted p-value < 0.05) enriched in neighborhood marker genes (Metascape’s over-representation analysis, see Methods; *Spatial cell niches*). The color scale represents Metascape’s enrichment score. (G) Colocalization networks illustrating preferential cell-cell contacts within the SIP syncytium-containing niches, across disease progression. Edges are drawn only between cell types (nodes) that exhibit preferential spatial contacts (adjusted p-value < 0.05 based on permutation test, see Methods; *Spatial cell niches*). Node size and edge width are proportional to the cell-type frequency and absolute colocalization z-score, respectively. Node proximity reflects the strength of spatial associations, with more strongly associated cell types positioned closer together. Connections between cell types involving fewer than 40 cells or less than 1% of each cell type population, are excluded from the analysis to prevent sporadic cell contacts from being mistakenly interpreted as preferential associations.

In the WT-*Tnf* ^ΔARE^ group, spatial clustering identified four mucosal and four immune-related niches, two niches dominated by immune and stromal populations, as well as two niches with broader cellular compositions and spatial distributions (Fig. 4D). In contrast to the expansion of selected mucosal compartments observed in AKR-SAMP ilea, epithelial-containing niches in WT-*Tnf* ^ΔARE^ mice showed a pronounced reduction (Fig. 4E). These spatial domains, spanning the stem cell compartment to the upper villus, were functionally enriched in proliferative and metabolic epithelial pathways (Fig. 4F). Their depletion is consistent with previous reports of impaired stem cell maintenance, Paneth cell dysfunction and extensive disruption of villus architecture ^33^. Conversely, nearly all immune-associated niches, encompassing populations involved in innate and adaptive immune responses, increased proportionally in abundance (Fig. 4E). This expansion reflects previously reported observations of pronounced plasma cell accumulation and the formation of TLOs and granulomas in *Tnf* ^ΔARE^ pathology. A distinct vascular niche was also identified characterized by blood and lymphatic endothelial cells, with functional enrichment in pathways associated with vessel development and leukocyte migration (Fig. 4D, F). Notably, this niche expanded at 12 weeks of age, in agreement with previous reports of LEC expansion at this disease stage ^7^, before declining in abundance by six months (Fig. 4E). In parallel, a stromal-immune niche, predominantly comprising stromal and plasma cells and associated with structural and immune-related processes, was also observed, although it showed a moderate decline during advanced disease (Fig. 4D, E). Finally, as in the AKR-SAMP model, we identified a muscle layer-associated niche containing SIP fibroblasts, which was enriched in pathways related to ECM organization and neuronal function. Notably, in *Tnf* ^ΔARE^ tissues this niche also displayed enrichment for OSM signaling, potentially reflecting a dominant inflammatory state within the muscular compartment (Fig. 4D, F). Unlike the pronounced, severity-associated expansion observed in AKR-SAMP intestinal samples, the SIP syncytium niche exhibited only a modest increase in diseased WT-*Tnf* ^ΔARE^ ilea (Fig. 4E).

Overall, the two models displayed distinct patterns of epithelial and mesenchymal remodeling. In AKR-SAMP tissues, the mucosal architecture retained a recognizable crypt-villus organization, with disease-associated changes characterized by expansion of the stem cell compartment and loss of absorptive enterocytes. This was accompanied by a pronounced, disease-prominent expansion of the muscle-associated niche, pointing to progressive remodeling beyond the mucosal compartment. By comparison, WT-*Tnf* ^ΔARE^ tissues exhibited a more extensive loss of epithelial-associated niches, consistent with profound disruption of epithelial homeostasis and villus architecture. This was accompanied by a broad expansion of immune-associated niches, together with dynamic changes in vascular and stromal-immune compartments across disease progression.

### Cellular dynamics of the SIP syncytium fibroblast niche in inflammatory and fibrotic ileitis

Focusing on the SIP fibroblast-containing niches, we next investigated the spatial organization and remodeling of the SIP unit across disease progression (Fig. 4G). In both models, SIP fibroblasts were consistently mapped in close spatial proximity to SMCs and ICC, supporting their association with the core components of the SIP syncytium. This cellular ensemble was additionally positioned in proximity to mesothelial cells lining the intestinal serosa, highlighting the spatial organization of this specialized muscle-restricted compartment. Under homeostatic conditions, SIP fibroblasts also exhibited close spatial associations with cells of the ENS, suggesting a potential anatomical link between the SIP syncytium and enteric neuronal networks.

Interestingly, the spatial relationships of SIP fibroblasts with their surrounding cellular environment diverged substantially between the two disease models. In SAMP mice, disease progression was associated with increased spatial proximity between SIP fibroblasts and the ENS, suggesting preservation or reinforcement of their anatomical relationship in the context of progressive muscular remodeling. This was accompanied by a gradual enrichment of mast cells and macrophages in the immediate vicinity of SIP fibroblasts, indicating the progressive infiltration of inflammatory cells into the SIP-associated microenvironment. These observations are particularly relevant considering the preferential accumulation of mast cells within the SAMP muscularis propria and suggest that the SIP syncytium may represent an important interface between stromal, neuronal and immune components during fibrotic remodeling.

In contrast, *Tnf* ^ΔARE^ mice exhibited a progressive weakening of the spatial association between SIP fibroblasts and the ENS, with ENS populations becoming gradually underrepresented within the SIP-associated niche. At the earlier disease stage (12 weeks), SIP fibroblasts were found in proximity to macrophages and cells of the broader immune cluster, reflecting the inflammatory environment of the muscular compartment. By six months of age, however, these immune-associated interactions were less prominent, and SIP fibroblasts were predominantly detected in association with SMCs and ICC.

Collectively, these findings identify the SIP fibroblast-containing compartment as a spatially organized cellular unit that undergoes distinct remodeling in inflammatory and fibrotic ileitis. While both disease models exhibit alterations in the cellular environment of SIP fibroblasts, SAMP pathology is characterized by their progressive accumulation and increased spatial association with ENS cells and inflammatory populations, contrasting with their depletion and weakening association with the ENS in the *Tnf* ^ΔARE^ ileitis. These divergent patterns suggest that remodeling of the SIP syncytium extends beyond changes in individual cell abundance, potentially involving disease-specific alterations in its multicellular organization and interactions with the surrounding tissue microenvironment. This positions SIP fibroblasts as particularly interesting candidates for investigating the contribution of the muscularis propria to the development of fibrostenotic CD.

### Distinct functional enrichment of SIP fibroblasts reflects human disease-associated stromal signatures

Having dissected the cellular microenvironment of SIP fibroblasts in *Tnf* ^ΔARE^ and SAMP pathologies, we next sought to investigate how the disease-specific alterations of the SIP syncytium niche are molecularly imprinted on SIP fibroblast transcriptional profiles. To this end, we applied functional enrichment analysis using GSEA for each disease group. In both models, SIP fibroblasts engaged in biological processes related to humoral response, complement activation, cytokine production and granulocyte migration (Fig. 5A). In *Tnf* ^ΔARE^ fibroblasts, this immune-associated profile was further enriched in major cytokine signaling pathways (TNF, IFNγ, IL-6, M-CSF) establishing a dominant pro-inflammatory signature. Interestingly, in SAMP ilea, the comparatively milder inflammatory character of SIP fibroblasts appeared to co-exist with a distinctive enrichment for ECM-related pathways (ECM organization, collagen formation, fibronectin matrix formation, ECM proteoglycans) along with terms associated with altered mechanical cues and fibrotic responses (such as integrin cell surface interactions, focal adhesion, PDGF and mTORC1 signaling). Notably, this fibrotic signature was absent from *Tnf* ^ΔARE^ SIP fibroblasts highlighting a fundamental divergence in the functional programs of the SIP compartment between inflammation-dominant and fibrosis-prone ileitis.

**Figure 5:**
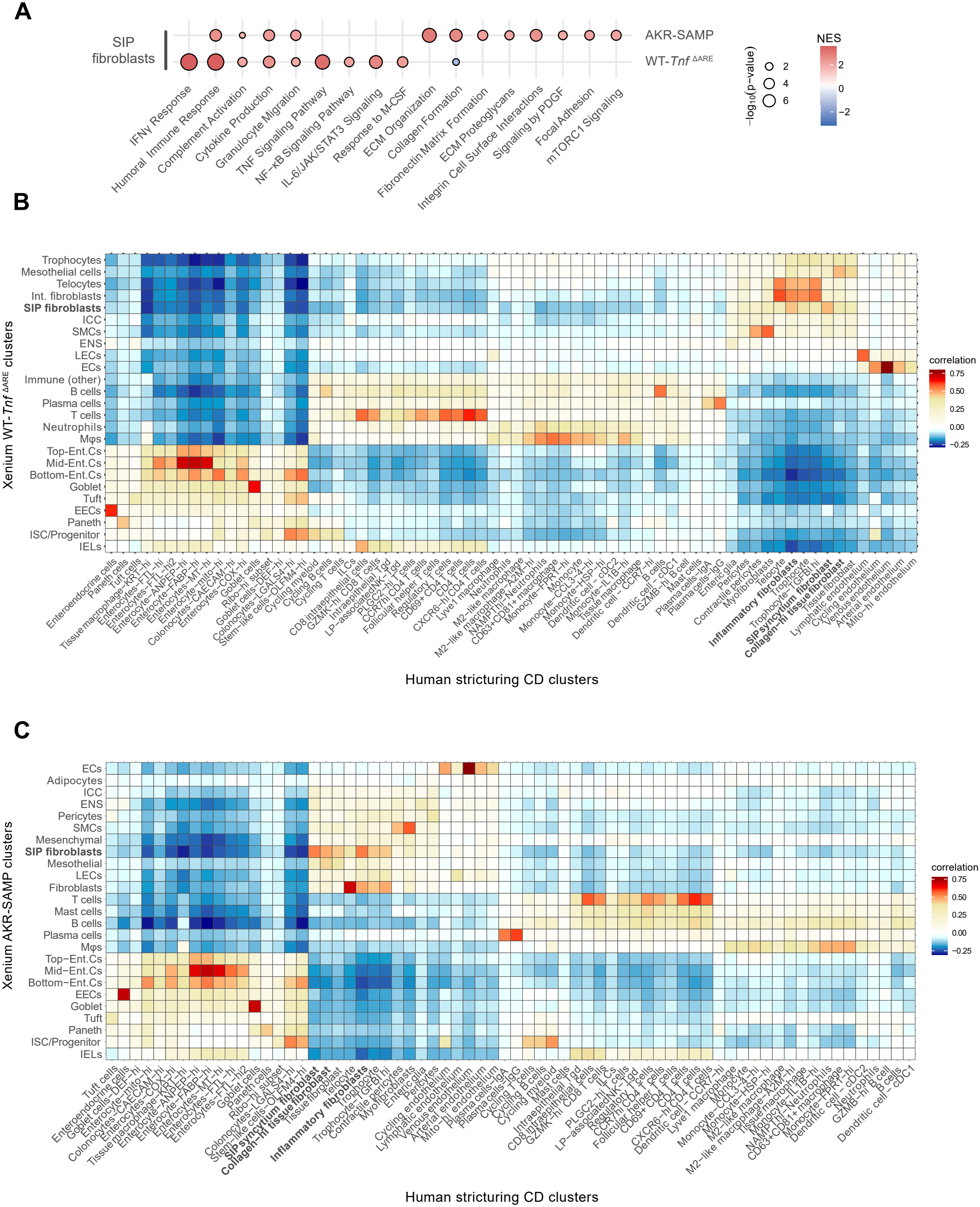
Distinct functional signatures in *Tnf* ^ΔARE^ and SAMP SIP fibroblasts reflect different aspects of human stromal pathology in stricturing CD. (A) Dot plot displaying transcriptional activation of significant inflammatory and fibrotic pathways (adjusted p-value < 0.05) in *Tnf* ^ΔARE^ and SAMP SIP fibroblasts across disease progression, as assessed with GSEA. (B-C) Heatmap of Pearson’s correlation coefficient between WT-*Tnf* ^ΔARE^ (B) or AKR-SAMP (C) Xenium clusters and single cell RNA sequencing data from patients with stricturing CD. Labels in bold correspond to human SIP and disease-specific fibroblast populations. Data were acquired from Kong *et al.* ^18^.

To assess the translational relevance of our findings, we performed cross-species correlation analysis leveraging a high-resolution transcriptomic atlas of human stricturing CD ^19^. In this dataset, diverse epithelial, immune and stromal cell types were identified, including distinct SIP syncytium, inflammatory and collagen-producing (collagen-high) fibroblast populations. The correlation analysis revealed strong correspondence between both murine Xenium clusters and human subsets across all compartments (Fig. 5B, C), highlighting the conservation of cellular identities between the two experimental models and human pathology. Focusing on SIP fibroblasts, cells from both *Tnf* ^ΔARE^ and SAMP mice exhibited substantial transcriptional similarity to human SIP and inflammatory fibroblast subsets, indicating that these murine populations capture shared features of human disease-associated stromal states (Fig. 5B, C). Intriguingly, SAMP SIP fibroblasts additionally displayed transcriptional correspondence with the human collagen-high population, pointing to a closer association with the fibrotic stromal landscape of stricturing CD (Fig. 5C). This observation is particularly compelling when considered alongside the pathway enrichment analysis, which uncovered a prominent ECM remodeling and fibrosis-associated transcriptional program in SAMP, but not *Tnf* ^ΔARE^, SIP fibroblasts. Furthermore, the spatial restriction of the collagen-high population to deeper bowel layers, including the muscularis propria and serosa, along with its enrichment in full-thickness resections of human intestinal strictures highlights the anatomical convergence of the two populations and enhances their relevance with fibrotic disease. Overall, the distinct functional signatures identified across the two murine models appear to reflect different aspects of human stromal pathology, providing a strong cross-species molecular link between murine SIP fibroblasts and disease-associated human fibroblast states.

## Discussion

The limited availability of experimental models recapitulating fibrostenotic ileal CD remains an important obstacle to understanding the mechanisms underlying intestinal fibrosis. Although SAMP mice reliably develop spontaneous ileitis with progressive fibrotic manifestations, their prolonged disease course and poor breeding efficiency complicate experimental investigation. Moreover, the cellular and spatial underpinnings of the fibrotic phenotype in this model remain incompletely characterized. By combining whole transcriptome and single cell ST technologies, the present study addresses this gap and identifies the muscularis propria as a previously underappreciated site of dynamic and coordinated stromal, immune and neuromuscular remodeling.

Our analyses pinpoint that chronic ileitis involves extensive epithelial and immune remodeling, irrespective of the fibrotic outcome. The convergence between Visium and Xenium in SAMP tissues links impaired metabolic functions to depletion of absorptive enterocytes, while increased proliferative activity corresponds to expansion of the stem cell progenitor compartment, collectively suggesting that chronic inflammation imposes a sustained regenerative demand. The depletion of IELs in both SAMP and *Tnf* ^ΔARE^ mice further indicates that the epithelial-associated immune compartment is also affected. Together with plasma cell accumulation, these findings parallel important features of human pathology described by Kong *et al*. ^19^, including decline of intraepithelial CD8^+^ T cells and absorptive enterocytes, as well as enrichment of IgG plasma cells. Importantly, however, these shared alterations do not appear sufficient to determine fibrotic progression, suggesting that the tissue response of deeper intestinal layers may be more discriminating.

Indeed, our findings place the muscularis propria at the center of the fibrotic response. The convergence of Visium-derived ECM, TGF-β and wound-healing signatures with Xenium-resolved accumulation of SIP fibroblasts and expansion of an ECM-enriched muscle-associated niche supports an active contribution of this compartment to intestinal remodeling. This response was accompanied by preferential mast cell accumulation and increased spatial association of SIP fibroblasts with macrophages and the ENS. Furthermore, the enrichment of KIT receptor and neuroinflammatory pathways, together with alterations in neurotransmitter-associated processes, raises the possibility that fibrosis involves coordinated remodeling of the neuromuscular microenvironment rather than isolated activation of matrix-producing fibroblasts. The SIP syncytium may therefore represent an important anatomical interface through which inflammatory, neuronal and stromal signals converge during muscular remodeling. Aspects of this area can be the focus of future studies, and our spatial atlas could prove useful in the exploration of such hypotheses.

The comparison with the *Tnf* ^ΔARE^ model provides an important distinction between inflammatory activation and fibrotic remodeling. Despite substantial transmural inflammation and inflammatory signaling within the muscularis propria, *Tnf* ^ΔARE^ mice did not reproduce the ECM-associated transcriptional program of SAMP SIP fibroblasts. This distinction is particularly relevant considering a debate on the proposed fibrotic phenotype of *Tnf* ^ΔARE^ mice. Steiner *et al*. ^34^ proposed aged *Tnf* ^ΔARE^ mice as a model of intestinal fibrosis, whereas our group subsequently challenged this interpretation, questioning whether the reported alterations demonstrated bona fide fibrotic remodeling ^35^. By evaluating *Tnf* ^ΔARE^ pathology alongside the established fibrosis-prone SAMP model using complementary histological and spatially informed molecular approaches, our study provides additional comparative evidence that pronounced chronic inflammation and fibrotic remodeling represent distinguishable tissue responses. Although our observations cannot exclude fibrosis under different experimental settings or genetic backgrounds, they emphasize the importance of evaluating ECM deposition and stromal activation rather than inferring fibrosis from intestinal wall thickening or transmural inflammation alone.

The relevance of this distinction extends to human disease. Kong *et al*. identified distinct fibroblast populations in stricturing CD, including collagen-high fibroblasts preferentially localized to deeper intestinal layers. The transcriptional correspondence between these cells and SAMP SIP fibroblasts, together with their anatomical convergence in the muscularis propria and adjacent compartments, provides a compelling link between experimental ileitis-associated fibrosis and human stricturing pathology. While the human atlas establishes the presence of a pathogenic stromal population in strictures, our study provides an experimental spatial framework to investigate its organization and remodeling in relation to the SIP syncytium. This connection positions muscle-restricted SIP fibroblasts as relevant candidates for investigating the contribution of the muscularis propria to fibrostenotic disease.

Although studies in mouse models of ileitis have led to the development of several therapeutic strategies for IBD, the vast majority have focused on controlling intestinal inflammation, with very few addressing other aspects of disease pathology, such as tissue remodeling and fibrosis. The limited translation of preclinical findings into effective human therapies may partly reflect the inability of any single mouse model to capture the full spectrum of ileitis manifestations, as well as the considerable heterogeneity of human CD. In this context, we propose that the *Tnf* ^ΔARE^ and SAMP models offer complementary approaches to studying ileitis, as they recapitulate distinct aspects of disease pathology and provide opportunities to investigate different disease-associated mechanisms and therapeutic targets. Combining insights from these models may therefore broaden our understanding of ileal disease and facilitate the identification of novel therapeutic strategies beyond the suppression of inflammation.

Conclusively, our findings identify the intestinal muscle layer as an important compartment in ileitis-associated fibrosis and highlight SIP fibroblasts as potential mediators of its neuroimmune-stromal remodeling. By drawing parallels between tissue-wide transcriptional changes, cell-resolved spatial alterations and human disease-associated fibroblast populations, this study provides a foundational resource for future exploration of the mechanisms that distinguish chronic intestinal inflammation from transition to fibrostenotic CD.

## Methods

### Mice

*Tnf* ^ΔARE^ mice have been previously described ^20^. WT and *Tnf* ^ΔARE^ mice were bred and maintained on a C57BL/6J genetic background under specific pathogen-free conditions. AKR (JAX stock #000648) and SAMP/YitFc (JAX stock #009355) mice were obtained from the Jackson Laboratory and maintained under BSL-2 conditions. All mice were routinely observed for morbidity and euthanized when needed according to animal welfare. Experiments were performed in accordance with all current European and national legislation and were authorized by the Institutional Committee of Protocol Evaluation in conjunction with the Veterinary Service Management of the Hellenic Republic Prefecture of Attica.

### Histology

Mouse terminal ilea were harvested, flushed with modified Bouin’s fixative (50% ethanol / 5% acetic acid in dH_2_O), incised longitudinally and prepared in swiss rolls, as previously described ^57^. Following overnight fixation in 10% formalin at 4℃, swiss rolls were embedded in paraffin and cut in 4 μm sections using a SLEE medical microtome. Formalin-fixed paraffin-embedded (FFPE) sections were subsequently deparaffinized, rehydrated (xylene and descending ethanol gradients), mounted on glass slides and stained with hematoxylin and eosin (H&E) or Sirius red (SR) using standard protocols. H&E- and SR-stained tissue sections were scanned and visualized using an Olympus SLIDEVIEW VS200 slide scanner (Olympus/Evident Scientific) with a 20x objective lens. Whole-tissue images were acquired for subsequent histological examination.

### Immunostaining

Immunofluorescence analysis was performed on FFPE samples. 4 μm-tissue sections were subjected to antigen retrieval in 10 mM Sodium citrate buffer supplemented with 0.05% Tween 20 with microwave heating. Tissues were subsequently permeabilized with 0.03% Triton-X in PBS for 30 minutes and further incubated in blocking solution containing 2% albumin in PBS for 1 hour to prevent unspecific antibody binding. Immunostaining was then performed using primary antibodies against DCLK1 (ab109029, Abcam), CD45 (AF114, R&D Systems) and TPSB2 (PA5-119480, Invitrogen). Antigen-specific signals were visualized using the fluorescently labelled secondary antibodies Alexa Fluor 647-conjugated goat anti-rabbit IgG (A21244, Thermo Fisher Scientific), Alexa Fluor 647-conjugated donkey anti-goat IgG (A21447, Thermo Fisher Scientific) and Alexa Fluor 488-conjugated donkey anti-rabbit IgG (A21206, Thermo Fisher Scientific), respectively. Nuclei were stained with DAPI (D1306, Invitrogen) and sections were mounted with Fluoroshield (F6182, Sigma).

Immunofluorescence images were acquired using an Olympus SLIDEVIEW VS200 slide scanner (Olympus/Evident Scientific) equipped with a fluorescence imaging system. Image acquisition was performed using a 20x objective lens in Virtual-Z mode, allowing the collection of multiple focal planes along the Z-axis. The acquired Z-stacks were subsequently processed using the Extended Focal Imaging (EFI) function to generate composite images with an extended depth of field. The resulting EFI composite images were used for quantification analysis.

Cell quantification was performed using a semi-automated image analysis workflow in QuPath (v0.6.0). DAPI-based nuclear detection and cell expansion were performed using predefined detection parameters. Fluorescence intensity thresholds were established for each target marker using single-measurement classifiers, enabling automated classification and quantification of positive cells.

### Tissue preparation for spatial transcriptomics

Terminal ilea were harvested, flushed with sterile PBS supplemented with 0.2 U/μl RNase inhibitor (RNase OUT, Sigma, 10777019), prepared as Swiss rolls on ice, fixed in formalin, and embedded in paraffin, as described above. 5 μm tissue sections were subsequently prepared following the manufacturer’s protocols. The sections were subsequently transferred to a ribonuclease-free water bath maintained at 42°C and collected onto SuperFrost Plus microscope slides (Visium CytAssist) or mounted directly onto the fiducial-framed sample area of a Xenium slide. The slides were incubated in an oven at 42°C for 3 hours, followed by drying overnight in a desiccator under standard vacuum conditions.

### Visium CytAssist spatial transcriptomics

Deparaffinization and hematoxylin and eosin (H&E) staining were carried out in accordance with the manufacturer’s recommendations provided in the Visium User Guide (CG000520). Prior to deparaffinization, tissue sections were incubated at 60°C for 2 hours in a drying oven. Paraffin removal was performed using xylene, followed by tissue rehydration through a graded ethanol series. Following H&E staining, the sections were mounted using 85% glycerol for subsequent imaging.

Bright-field images of the H&E-stained tissue sections were acquired using an Olympus Slide Scanner VS200 at 20x magnification. Following image acquisition, coverslips were removed by immersing the slides in Milli-Q water until spontaneous detachment occurred. Following H&E imaging and coverslip removal, tissue sections were further processed according to the manufacturer’s protocol described in the Visium CytAssist Gene Expression User Guide, including the gene expression workflow and library preparation steps. The resulting libraries were subsequently sequenced on a DNBSEQ-G400 sequencer.

### Xenium spatial transcriptomics

Xenium experiments were conducted following the manufacturer’s recommended workflow, using the predesigned Xenium Prime 5K Mouse Pan Tissue & Pathways Panel, which enables the detection of 5,000 target genes. Briefly, Xenium slides with 5 μm-thick tissue sections were subjected to sequential thermocycler-based incubation steps to facilitate probe hybridization, ligation, and amplification. Imaging, image processing, decoding, quality score generation and multimodal segmentation were automatically performed on a Xenium Analyzer instrument (10x Genomics). Data was acquired on instrument software version 3.2.1.2 and Onboard analysis version 3.2.0.7.

### Xenium data

#### Data processing

The Xenium spatial transcriptomic data were generated using the Xenium Prime 5K Mouse Pan-Tissue and Pathways Panel and staining for cell segmentation was performed using the Xenium Multi-Tissue Stain Mix (PN-2000991; 10x Genomics). Image processing, cell segmentation, image registration, decoding, and deduplication were carried out directly on the Xenium instrument using the Xenium Onboard Analysis pipeline (v3.1.0; 10x Genomics). For each sample, cells with total transcript counts below the 5th or above the 98th percentile were excluded from subsequent analyses.

Cells were embedded in a space that accounts for both the transcriptomic profiles of individual cells and those of their immediate spatial neighbors, using the BANKSY algorithm ^37^. The input expression matrices were normalized by total transcript counts per cell (library-size normalization), with counts scaled to unity across cells. The mean neighborhood expression matrix (H0) and the azimuthal Gabor filter (AGF) matrix (H1) were computed using computeBanksy, with the number of nearest neighbors set to 15 and 30, respectively.

Samples from 12 weeks of age wild-type mice (WT) and *Tnf* ^ΔARE^ mice (12 weeks and 6 months) were grouped together (WT:*Tnf* ^ΔARE^ group), whereas samples from AKR mice (36 weeks) and SAMP mice (36 and 45 weeks) formed a separate group (AKR:SAMP group). Within each group, the BANKSY matrices were merged, retaining only genes detected across all samples in the respective group. Principal component analysis (PCA) was subsequently performed using runBanksyPCA, with the spatial weighting parameter (λ) set to 0.2 to facilitate spatially informed cell-type identification.

The first 20 principal components were used for sample integration within each group using Harmony ^36^. The diversity clustering penalty (θ) and the soft k-means cluster width (σ) were set to 1.5 and 0.15, respectively, while the number of clusters in the Harmony model was set to 100. A k-nearest-neighbor graph was then constructed in the integrated embedding ^38^ using Seurat’s FindNeighbors function, with k = 20. Graph-based clustering was performed using the Leiden algorithm, as implemented in igraph ^39^.

To identify cell types, initial clusters containing mixed cell populations were subjected to iterative subclustering. This process was repeated until transcriptionally distinct populations with well-defined expression profiles could be identified based on the expression of selected marker genes. Subclusters sharing the same marker gene expression profiles were subsequently merged.

### Spatial neighboring relations

Spatial neighbors were identified for each Xenium sample using Delaunay triangulation ^40^. To remove spurious long-range connections, cell-cell connections whose euclidean distance in tissue coordinates exceeded the 95th percentile of the sample-specific distribution of neighbor distances were discarded. Given the close spatial proximity of adjacent villi, epithelial-epithelial connections were subjected to more stringent filtering, with those exceeding the 85th percentile of the corresponding epithelial-epithelial distance distribution removed. Each cell’s neighborhood was further restricted to cells within a distance equal to or smaller than that of its 12th-nearest neighbor, retaining all neighbors tied at this distance.

Because the samples were prepared as Swiss rolls, anatomically distant regions of the ileum were brought into close spatial proximity, resulting in artificial connections between epithelial cells and cells in the outer muscle layer. To prevent such cell pairs from being considered neighbors, all connections between epithelial and mesothelial cells were removed. The resulting spatial neighborhood relationships were visualized as an interactive network using Dash Cytoscape ^41^, enabling their inspection and subsequent manual curation.

### Spatial cell niches

Spatial cell niches (neighborhoods) were identified using CellCharter ^42^. For each sample, cells and their spatial relationships were represented as a graph. To exclude tissue debris from the analysis, cells belonging to connected components of the graph with less than 10 members were removed. Within each sample group (WT:*Tnf* ^ΔARE^ and AKR:SAMP), the integrated Harmony embeddings were used as cell-level features. For each cell, these features were aggregated with the ones of its neighboring cells up to the third neighborhood layer (3rd-order neighbors). Niches were then obtained by clustering the aggregated features, and the optimal number of niches was selected using CellCharter’s cluster stability analysis.

For each sample group, cell-type enrichment in each spatial niche was quantified by an enrichment score, defined as the log2 ratio of the cell type’s frequency within the niche to its frequency across all cells of that group. To stabilize estimates for small niches and rare cell types, each niche was supplemented with 5 pseudocounts, distributed across cell types according to their background frequencies. Positive and negative values indicate over- and under-representation, respectively.

To functionally annotate the identified spatial niches, cells were stratified by niche assignment within each sample group (WT:*Tnf* ^ΔARE^ and AKR:SAMP), irrespective of cell type. Marker genes for each niche were identified by comparing its cells with those of all other niches using the Wilcoxon rank-sum test, as implemented in Seurat ^43^. Genes with a positive log2 fold-change and a Bonferroni-adjusted p-value < 0.05, were considered niche-associated markers. These markers were subsequently used for pathway enrichment analysis using Metascape ^44^.

### Xenium cell colocalization analysis (cell-cell contact)

Cell–cell colocalization analysis was performed to identify non-random patterns of spatial association between cell types characterizing tissue organization and its changes during disease progression. Specifically, the analysis aimed to discern cell-type pairs exhibiting preferential physical proximity relative to random expectations based on their abundances.

To this end, a permutation-based statistical test was performed. The graph defining the neighboring cell pairs was kept fixed, while cell-type labels were randomly permuted across cells over 5,000 iterations. Permutations were performed independently within each niche to account for niche-specific cell-type abundances. For each cell-type pair, the observed number of cell–cell contacts was compared with the corresponding null distribution generated by the permutations. One-sided empirical p-values were calculated as the proportion of permutations yielding a number of contacts greater than the observed value, divided by the total number of permutations. Colocalization z-scores were calculated for each cell-type pair as the difference between the observed number of contacts and the mean number of contacts across permutations, divided by the standard deviation of the corresponding null distribution. The permutation algorithm was implemented in Python 3.10.12 ^45^, using NumPy 1.26.2 for numerical computations ^46^.

Colocalization patterns were visualized as graphs using the igraph R package ^47^, with nodes representing cell types and edges connecting pairs of cell types exhibiting statistically significant enriched contacts. Node positions were determined using the force-directed layout algorithm of Fruchterman and Reingold ^48^. A hyperbolic tangent transformation was applied to the colocalization z-scores and the resulting values were set as weights of the layout algorithm, placing cell types with stronger contact preferences closer to one another. Edge widths were scaled proportionally to the absolute colocalization z-scores, reflecting the strength of the enrichment of contacts between cell types.

### Differential gene detection across disease severity

To account for the limited sensitivity of the Xenium gene expression panel, gene expression was binarized across all samples for each cell and gene (1 = at least one transcript detected, 0 = no transcript detected). Within each group (WT:*Tnf* ^ΔARE^ and AKR:SAMP), samples were ordered according to increasing disease severity and encoded as an ordinal numeric score (0 & 1 for WT:*Tnf* ^ΔARE^ group; -1, 0 & 1 for AKR:SAMP group). For each gene, detection (0/1) was modeled with Firth’s penalized logistic regression ^49^, with disease severity included as the covariate of interest. The log-transformed total number of transcripts per cell was included as an additional covariate to account for differences in overall transcript detection rates between cells. Both covariates were centered and scaled prior to model fitting. Genes detected in fewer than five cells within the cell-type population of interest were excluded from downstream analyses.

For each group, genes were ranked according to a signed test statistic, calculated as sign(β) × χ², where β represents the estimated log-odds coefficient for disease severity and χ² represents the corresponding test statistic from the Firth’s penalized logistic regression model. The ranked lists were used for preranked gene set enrichment analysis (GSEA) to identify disease-associated pathway changes (see Gene set enrichment analysis section).

### Visium spatial data

#### Quality control and normalization

FASTQ files were processed using Space Ranger (v2.0.1; 10x Genomics) to quantify and map gene expression onto the corresponding H&E-stained tissue sections. The spots under tissue, selected automatically by Space Ranger, were manually reviewed and curated using 10x Genomics Loupe Browser to refine tissue boundaries and exclude spots located outside the tissue area.

Quality control filtering was performed by retaining genes detected in at least three spots and spots with at least 200 detected genes. Count matrices were subsequently normalized using the SCTransform algorithm ^50^, as implemented in Seurat. UMI counts and cell-cycle effects were regressed out during normalization, with cell-cycle scores calculated based on S- and G2/M-phase-associated gene sets ^51^.

#### Integration and clustering

The three samples (harvested from AKR at 36 weeks of age, SAMP at 36 weeks of age and SAMP at 45 weeks of age) were integrated using Seurat’s canonical correlation analysis (CCA), based on the first 20 principal components. Unsupervised clustering was performed using the Leiden algorithm at a resolution of 0.1, identifying four distinct clusters corresponding to anatomical tissue layers (Mucosa, Crypts-Submucosa, Muscle layer and Tertiary lymphoid structures/organs).

#### Differential expression analysis across disease severity

Differential expression across disease severity was analyzed independently in each of three anatomical layers (mucosa, crypts–submucosa and muscle layer) using Monocle 3 (v1.3.7) ^52^. For each gene expressed in at least 10 spots within a layer, spot-level counts were fitted with a negative binomial generalized linear model with a log link. Genotype was encoded as an ordinal numeric score (−1, 0, 1) reflecting increasing disease severity, and the log of each spot’s size factor was included as an offset to account for differences in library size. The dispersion parameter was estimated separately for each gene and layer. Genes whose models converged were ranked by the Wald z-statistic of the genotype coefficient, and the ranked lists were used for pre-ranked gene set enrichment analysis (GSEA) to identify severity-associated pathway changes occurring within distinct anatomical layers (see Gene set enrichment analysis section).

#### Gene set enrichment analysis

GSEA was performed using all gene sets retrieved from the Hallmark, Gene Ontology (GO; Biological Process, Cellular Component, and Molecular Function), Reactome, and WikiPathways databases through the msigdbr R package ^53^, and from the KEGG database using KEGGREST ^54^. Gene sets containing fewer than 5 or more than 500 genes were excluded from the analysis. GSEA was performed separately for each of the pre-ranked lists either from Xenium or Visium data. The number of permutations was set to 1,000, and the exponent applied to the gene-level ranking statistics when calculating enrichment scores was set to 0, resulting in equal weighting of all genes. {The number of permutations was set to 1,000 and equal weights were attributed to the gene-level ranking statistics when calculating enrichment scores.}

#### Correspondence between mouse and human cell types

Published single-cell RNA sequencing (scRNA-seq) data from small intestinal (including ileal), ascending colon and other colonic biopsies from 21 patients with Crohn’s disease (CD) and 10 individuals without inflammatory bowel disease (IBD) were retrieved from Kong *et al.* ^19^. Cells from all donors and intestinal regions were pooled. For the human data and each Xenium group separately, transcript counts were normalized by library size (scaled to 100 per cell), averaged per cell type and transformed as ln(1 + x). Each gene’s values were then divided by their sum across all cell types, yielding its relative expression across cell types independently of its overall expression level.

The analysis was restricted to mouse–human orthologues ^55^ that were included in the Xenium 5K panel and expressed in more than 200 cells in each Xenium group, excluding housekeeping genes ^56^ (1,893 orthologues in total). To match / (establish correspondence between) mouse and human cell types, Pearson correlations between their expression profiles were calculated for all pairs, with higher correlations indicating more similar patterns of preferential gene expression.

## Statistics

Statistical analyses were performed using GraphPad Prism 8.0.1 software and reported as mean values ± SEM. P-values of less than 0.05 were considered as statistically significant. P-values are depicted as * for p<0.05 and ** for p<0.01.

## Data availability

Spatial transcriptomics datasets generated in this study have been deposited in the GEO repository under accession code GSE361676 for the WT-*Tnf* ^ΔARE^ group, and GSE361679 for the AKR-SAMP/YitFc group. Human CD data (Kong *et al*., Nature Genetics, 2025) were downloaded from Single Cell Portal under the accession code SCP2959.

